# Prediction of residue-level protein hydrogen exchange using a physics-informed graph neural network and characterization of the information limits of mHDX-MS

**DOI:** 10.64898/2026.12.01.770242

**Authors:** Zhongyuan Kan, Haihong Zhou, Derrick Meinhold, Raoul Rosenthal, Mayuri Gupta

**Affiliations:** Merck & Co., Inc., Rahway, NJ, USA; WuXi AppTec, Natick, MA, USA

## Abstract

Hydrogen–deuterium exchange (HDX) measurements provide experimentally grounded views of protein stability and conformational accessibility, but the extent to which different HDX modalities can supervise residue-level machine-learning models remains unclear.

Motivated by the recent release of high-throughput intact-protein multiplexed HDX-MS (mHDX-MS) data, we developed a physics-informed graph neural network for residue-level HDX protection prediction that integrates large-scale weak HDX constraints with sparse residue-resolved HDX-NMR supervision. Proteins were represented as multi-relational residue graphs with backbone, hydrogen-bond-like, and spatial edges. Node features encoded amino acid chemistry, burial/exposure, local geometry, source/topology indicators, and explicit Best–Vendruscolo (BV)-derived terms. Weak supervision was derived from 3,590 proteins in the mHDX-MS dataset using sorted opening-energy profiles matched through a permutation-invariant distributional loss, whereas strong supervision was provided by 16 residue-resolved HDX-NMR anchor proteins curated from the mHDX-MS study and previous literature. In leave-one-protein-out evaluation, the final joint model achieved mean Pearson and Spearman correlations of 0.437 and 0.407, respectively, with a mean absolute error of 0.821, and significantly outperformed classical structure-based baselines, including BV (Pearson 0.320; paired bootstrap Δr = +0.117, 95% CI [+0.037, +0.197], P(favorable) = 0.998). A strong-only model trained on residue-resolved anchors performed nearly as well (Pearson 0.428; Δr vs. BV = +0.107, 95% CI [+0.032, +0.178]), whereas weak-only training from intact-protein mHDX-MS labels alone remained uninformative for residue-level prediction (Pearson 0.049). Together with prior work, these results indicate that intact-protein mHDX-MS provides faithful distribution-level energetic constraints but is inherently limited for residue-level supervision on its own because it does not resolve residue identity. More broadly, our findings identify label resolvability as a key determinant of what HDX measurements make learnable in machine-learning models and suggest that future progress is likely to depend on higher-throughput HDX modalities that retain at least partial residue disambiguation.

## Introduction

Hydrogen–deuterium exchange (HDX) of backbone amide hydrogens provides a powerful experimental window into protein stability, native-state fluctuations, and conformational accessibility in solution [1–8]. Under EX2 conditions, exchange protection factors reflect the free-energy cost of transiently accessing exchange-competent conformations, linking measured exchange rates to local unfolding, cooperative stability, and allosteric communication [1,3,5,6]. Because exchange depends jointly on intrinsic chemical exchange rates, hydrogen bonding, burial, packing, and native-state dynamics, quantitative prediction of residue-level protection directly from structure remains a long-standing challenge in protein biophysics [9,10,17].

A range of computational approaches has been developed to interpret or predict HDX behavior. Classical structure-based models such as Best–Vendruscolo (BV) approximate residue protection using local hydrogen bonding and nonlocal contact density, providing a simple and physically interpretable baseline [20,21]. Other methods, including sequence- and structure-based protection-factor predictors and ensemble models such as COREX and DXCOREX, connect exchange observables to local sequence context, structural environments, and conformational free-energy landscapes [24,25,29–31]. HDX-guided molecular simulations and ensemble-reweighting approaches further use exchange measurements to refine or evaluate structural ensembles [26–28]; critically, the feasibility of incorporating HDX data into the modeling or validation of dynamic structural ensembles depends on how accurately a forward model can map a candidate structural state to expected exchange protection. More recently, machine-learning (ML) and hybrid physics/ML methods have begun to use HDX measurements for docking-model ranking, interaction-site inference, and localized-stability inference [36,37,39]. Together, these studies show that HDX-derived measurements can support useful structural inference when the supervised target matches the effective resolution of the experiment.

The recent release of high-throughput intact-protein multiplexed HDX mass spectrometry (mHDX-MS) data across thousands of proteins created an opportunity to revisit this question at scale [35]. In that study, intact-protein exchange measurements were used to infer ranked opening-energy profiles and to analyze protein energy landscapes across a broad designed-protein space [35]. From a machine-learning perspective, these data are attractive because they provide throughput and consistency well beyond what is typically available from residue-resolved measurements. At the same time, the study explicitly noted that mHDX-MS does not resolve which inferred opening energy corresponds to which residue [35]. Instead, it reports a ranked distribution of opening energies across exchangeable sites. A dataset can therefore faithfully capture the distribution of energetic protections within a protein without specifying the residue identity of each value.

This difference in experimental resolution matters for learning. Residue-resolved HDX-NMR directly associates protection values with specific sequence positions and can therefore supervise residue-level prediction. Peptide-level HDX-MS provides intermediate-resolution constraints that may support subregion- or interface-level inference, especially when overlapping peptide maps improve residue disambiguation [34]. By contrast, intact-protein mHDX-MS provides global or distribution-level energetic information but not explicit residue assignments. We therefore reasoned that the learnability of residue-level protection from HDX data should depend on label resolvability: what information the experiment actually resolves relative to the target prediction task.

Here, we develop a physics-informed graph neural network (GNN) to predict residue-level HDX protection from protein structure [40,41]. By combining sparse residue-resolved HDX-NMR anchors with large-scale weak supervision from intact-protein mHDX-MS, we present a practical residue-level predictor that significantly outperforms classical structure-based baselines. At the same time, we show that intact-protein mHDX-MS alone does not provide sufficient information to support residue-level learning, even though it remains a valid source of distribution-level energetic constraints [35]. Therefore, we identify label resolvability as a central determinant of what HDX measurements make learnable in machine-learning models.

## Results

### A physics-informed GNN predicts residue-level HDX protection and significantly outperforms structural baselines

We first evaluated whether a physics-informed graph neural network (GNN) could predict residue-level HDX protection more accurately than classical structure-based baselines. Proteins were represented as multi-relational residue graphs with backbone, hydrogen-bond-like, and spatial edges, and node features encoded amino acid identity and physicochemistry, burial/exposure, local geometry, source/topology indicators, and explicit Best–Vendruscolo (BV)-derived terms. Performance was assessed in leave-one-protein-out cross-validation across 16 residue-resolved HDX-NMR anchor proteins drawn from the mHDX-MS study [35], the benchmark compiled by Nguyen et al. [42], and one additional literature source [43] (Table S4). For designed mini-protein folds, weak-training proteins sharing the held-out topology were excluded to reduce topology-level information leakage. We compared three supervision regimes for the learned model: weak-only, trained only on intact-protein mHDX-MS labels; strong-only, trained only on residue-resolved HDX-NMR anchors; and joint, trained with both weak and strong supervision.

Across all held-out proteins, the final joint model achieved a mean Pearson correlation of 0.437 ± 0.250 and mean Spearman correlation of 0.407 ± 0.222, with mean absolute error (MAE) 0.821 and mean top-20 precision 0.414 (Fig. 1A). This performance exceeded both the simple solvent-accessible surface area (SASA) and BV baselines. The SASA baseline achieved a mean Pearson correlation of 0.169 ± 0.253 and mean Spearman correlation of 0.152 ± 0.261, whereas the BV baseline achieved 0.320 ± 0.296 and 0.319 ± 0.280, respectively (Table S1). In paired per-protein comparisons, the joint GNN significantly outperformed both baselines, improving mean Pearson correlation by +0.117 over BV (95% CI [+0.037, +0.197], P(favorable) = 0.998) and by +0.269 over SASA (95% CI [+0.140, +0.401]; P(favorable) = 1.000) under paired bootstrap resampling across held-out proteins (Fig. 1B). The strong-only model likewise exceeded BV, but its relationship to the joint and weak-only models is more directly addressed in the supervision-regime analysis below (Fig. 3). Together, these results show that the present framework yields a practically useful residue-level HDX predictor that significantly exceeds classical structure-based baselines.

**Figure 1.**
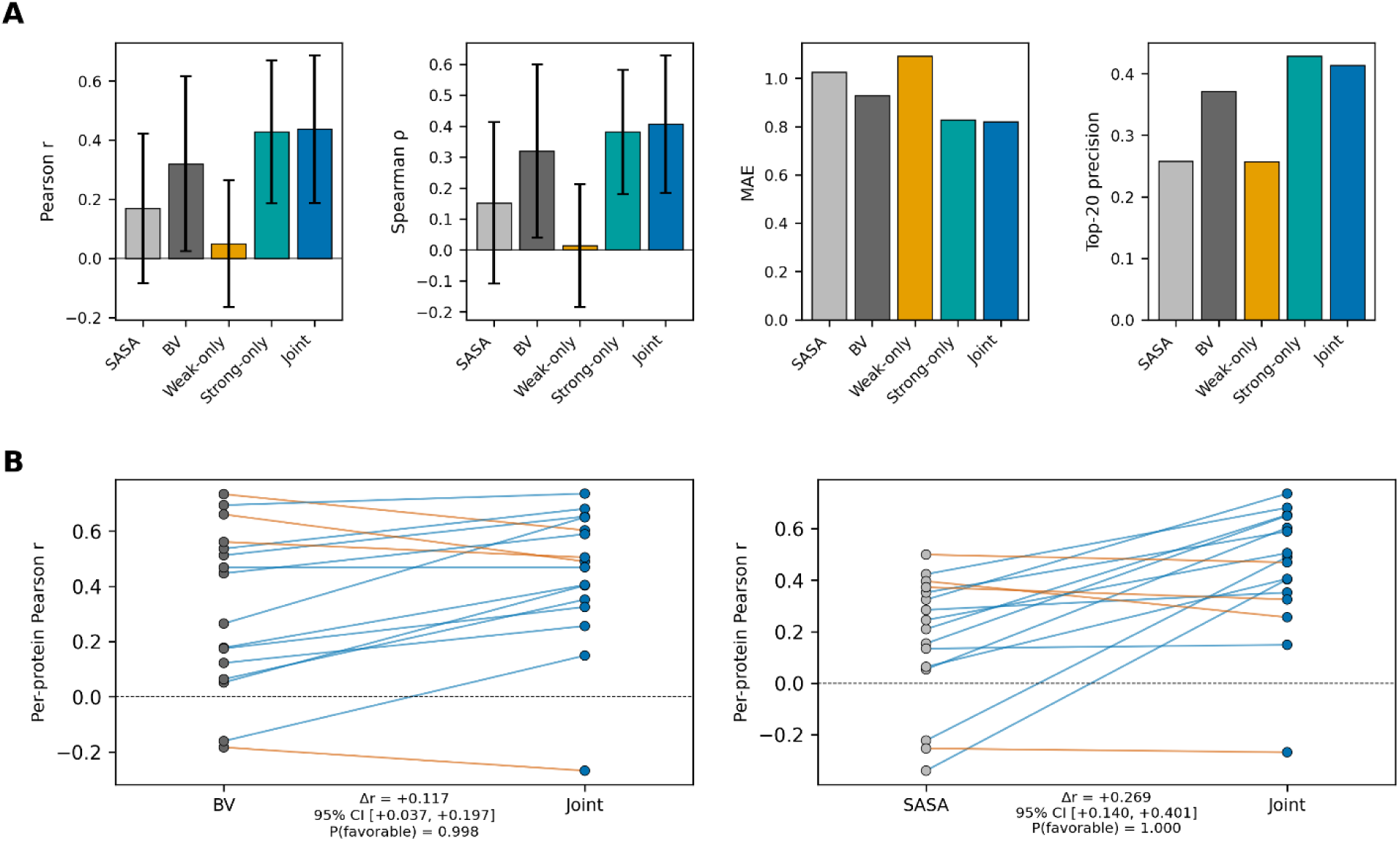
Benchmark performance against classical baselines. (A) Mean performance across the 16 leave-one-protein-out folds for the SASA and Best–Vendruscolo (BV) baselines and the weak-only, strong-only, and joint graph neural network (GNN) models, measured by Pearson correlation, Spearman correlation, mean absolute error (MAE), and top-20 precision (Table S1); error bars on the correlation metrics show the standard deviation across folds. (B) Paired per-protein Pearson comparisons of the joint model against the BV baseline (left; Δr = +0.117, 95% CI [+0.037, +0.197], P(favorable) = 0.998) and the SASA baseline (right; Δr = +0.269, 95% CI [+0.140, +0.401], P(favorable) = 1.000), based on paired bootstrap resampling across held-out proteins (10,000 replicates). Blue lines indicate proteins for which the joint model exceeded the baseline; orange lines indicate the reverse.

### Residue-level learnability depends on label resolvability

The strong contrast among the weak-only, strong-only, and joint supervision regimes indicates that the usefulness of HDX-derived labels depends critically on what the experiment actually resolves (Fig. 2). In the underlying high-throughput study [35], intact-protein mHDX-MS was used to infer ranked opening-energy profiles and to analyze protein energy landscapes at the level of distributions and aggregate thermodynamic quantities. That study explicitly noted, however, that these measurements do not resolve which inferred opening energy corresponds to which residue. The weak labels available from intact-protein mHDX-MS therefore provide a ranked distribution of opening energies across exchangeable sites, but not residue identity. This does not contradict the successful downstream use of mHDX-MS-derived opening energies in that study, because those analyses depend on ranked distributions and aggregate thermodynamic quantities rather than residue-specific assignments.

**Figure 2.**
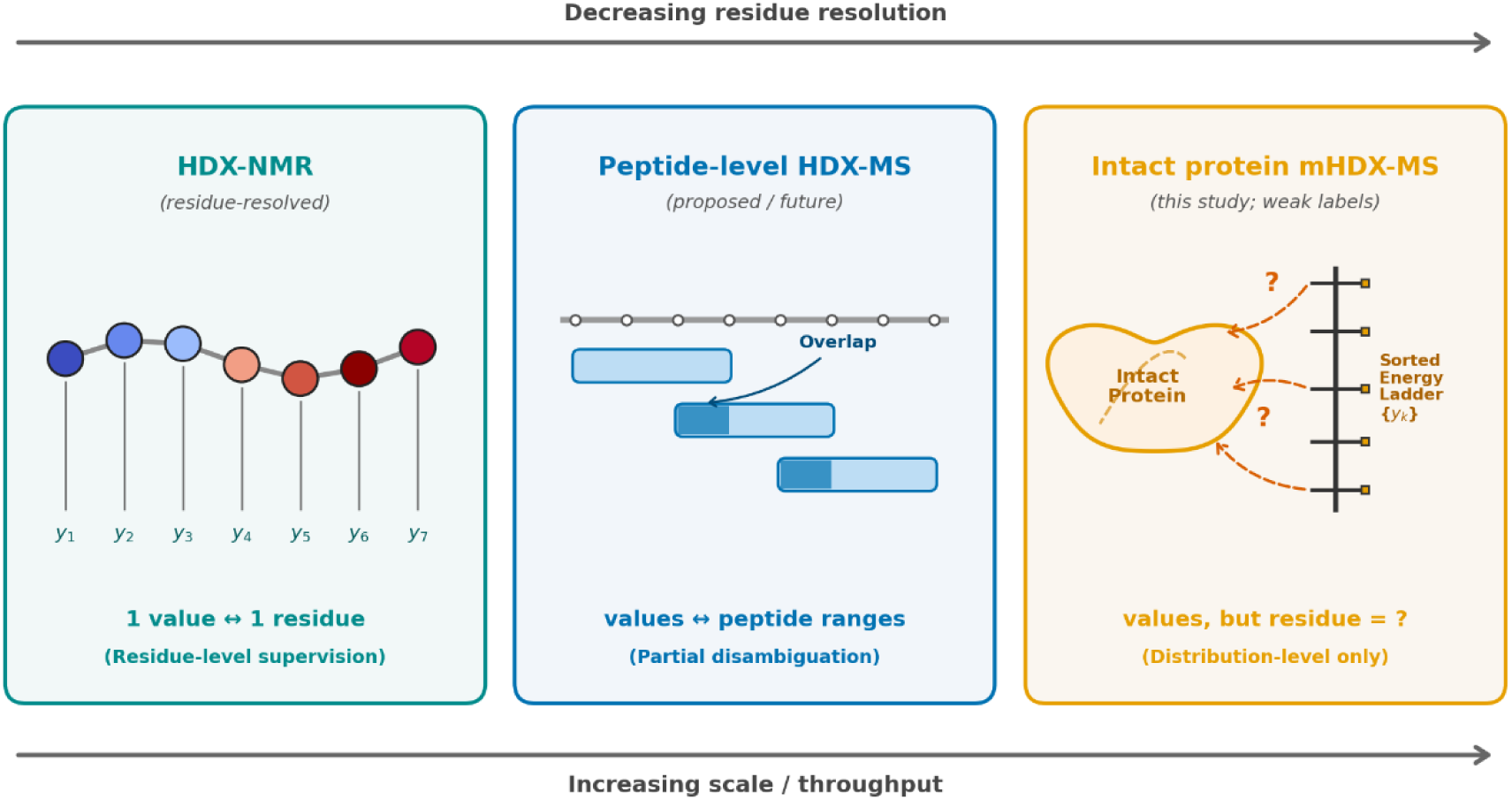
Label resolvability determines residue-level learnability from HDX data. HDX supervision regimes arranged by label resolution. Residue-resolved HDX-NMR assigns protection values to specific residues and enables direct residue-level supervision. Intact-protein mHDX-MS yields only a ranked distribution of inferred opening energies across exchangeable sites without residue identity, providing distribution-level supervision that is permutation-degenerate for residue assignment. Overlapping peptide-level HDX-MS is proposed as an intermediate future regime that combines larger scale with partial residue disambiguation.

**Figure 3.**
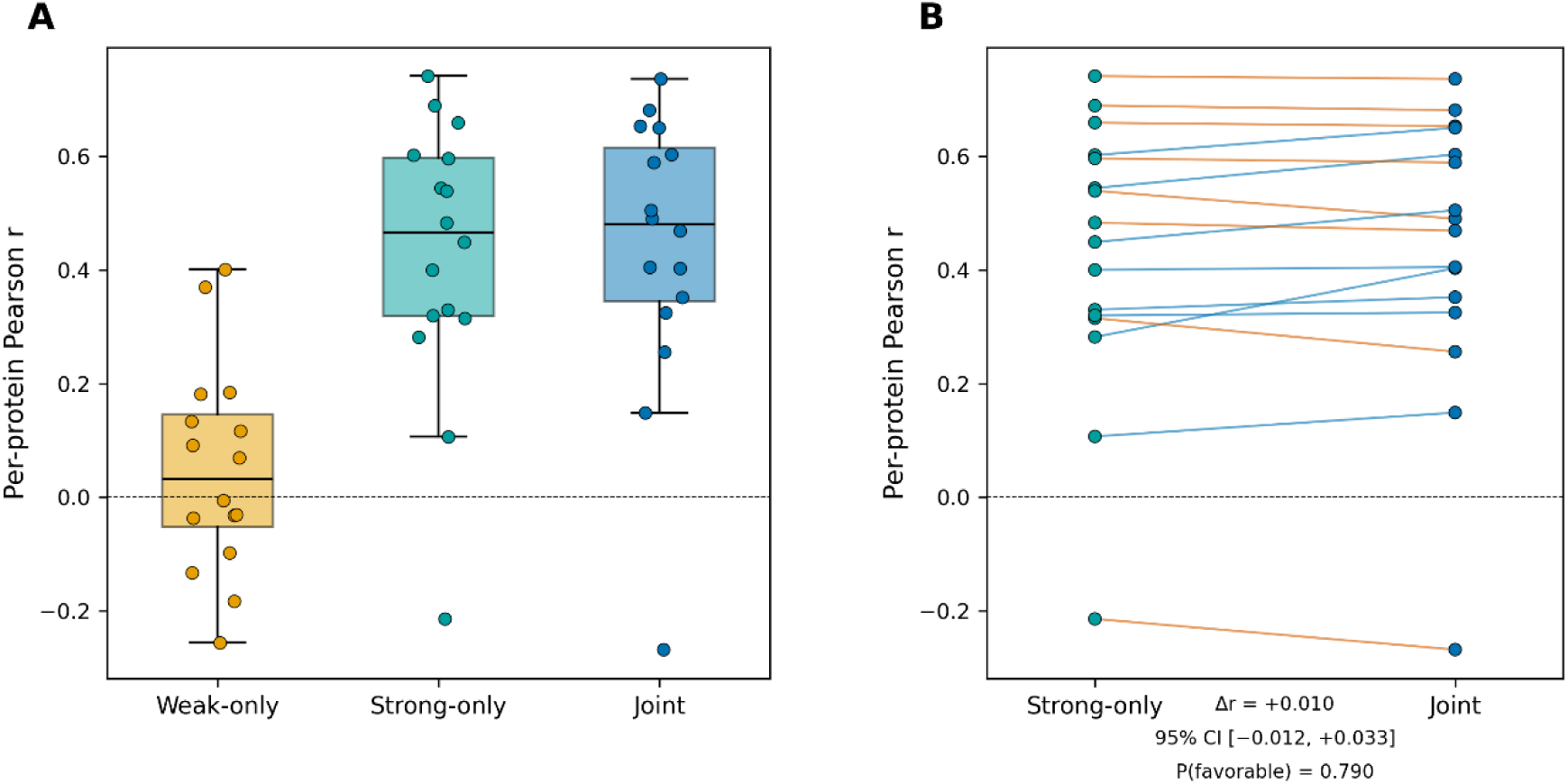
Supervision-regime dissection of residue-level HDX prediction. (A) Distribution of per-protein Pearson correlations across the 16 held-out proteins for the weak-only, strong-only, and joint models. Weak-only training from intact-protein mHDX-MS labels alone performed near chance, whereas strong-only and joint training achieved substantially higher residue-level accuracy; boxes show the interquartile range and median, and points show individual held-out proteins. (B) Paired per-protein comparison of the strong-only and joint models. Blue lines indicate proteins for which the joint model matched or exceeded the strong-only model, and orange lines indicate the reverse. Joint weak-and-strong supervision was compatible with residue-level learning but did not significantly exceed strong supervision alone (paired bootstrap Δr = +0.010; 95% CI [−0.012, +0.033]; P(favorable) = 0.790; 10,000 replicates).

This distinction explains why weak-only training failed at the residue level (Fig. 3A). Although the weak-only model could fit the mHDX-MS distributional target during training, it remained essentially uninformative when evaluated against residue-resolved HDX-NMR protection, performing near chance and well below the BV baseline (mean Pearson r = 0.049 ± 0.214; Table S1; Fig. 3A). By contrast, residue-resolved HDX-NMR anchors directly assign protection values to specific structural positions, thereby providing the information required for residue-level learning. The weak-only result is thus not a failure of mHDX-MS as an experimental modality, but a consequence of applying a distribution-level supervision signal to a residue-level prediction task.

Joint weak-and-strong training was fully compatible with residue-level learning but did not significantly improve accuracy beyond strong supervision alone (Fig. 3B). Although the joint model slightly outperformed the strong-only model in mean Pearson correlation (0.437 vs. 0.428), mean Spearman correlation (0.407 vs. 0.381), and MAE (0.821 vs. 0.827), the Pearson difference was not significant under paired bootstrap resampling (Δr = +0.010, 95% CI [−0.012, +0.033], P(favorable) = 0.790; Fig. 3B). The mHDX-MS weak signal can therefore be incorporated without degrading residue-level performance and may still provide a compatible distribution-level constraint, but in the present benchmark the residue-level predictive power of the model was driven primarily by the residue-resolved HDX-NMR anchors.

Together, these results establish a simple principle: residue-level learnability from HDX data depends on label resolvability. Residue-resolved HDX-NMR can directly supervise residue-level prediction, whereas intact-protein mHDX-MS provides faithful distribution-level energetic information [35] but remains permutation-degenerate with respect to residue identity. Intermediate-resolution modalities such as overlapping peptide-level HDX-MS may therefore offer a promising future regime by combining larger scale with partial residue disambiguation.

### Amino-acid physicochemistry and BV protection terms are the most informative feature groups

To identify which parts of the representation contributed most to prediction, we performed test-time feature-group ablations on the trained joint model (Fig. 4; Table S2). Zeroing the amino-acid identity and physicochemistry features produced the largest drop in mean Pearson correlation (Δr = −0.056) and mean Spearman correlation (Δρ = −0.076), together with an increase in MAE (+0.035). Ablating the BV protection terms also reduced performance substantially (Δr = −0.040; Δρ = −0.054; ΔMAE +0.027), whereas ablating the source and topology indicators (dataset provenance and designed-fold class) had essentially no effect across metrics (Table S2).

**Figure 4.**
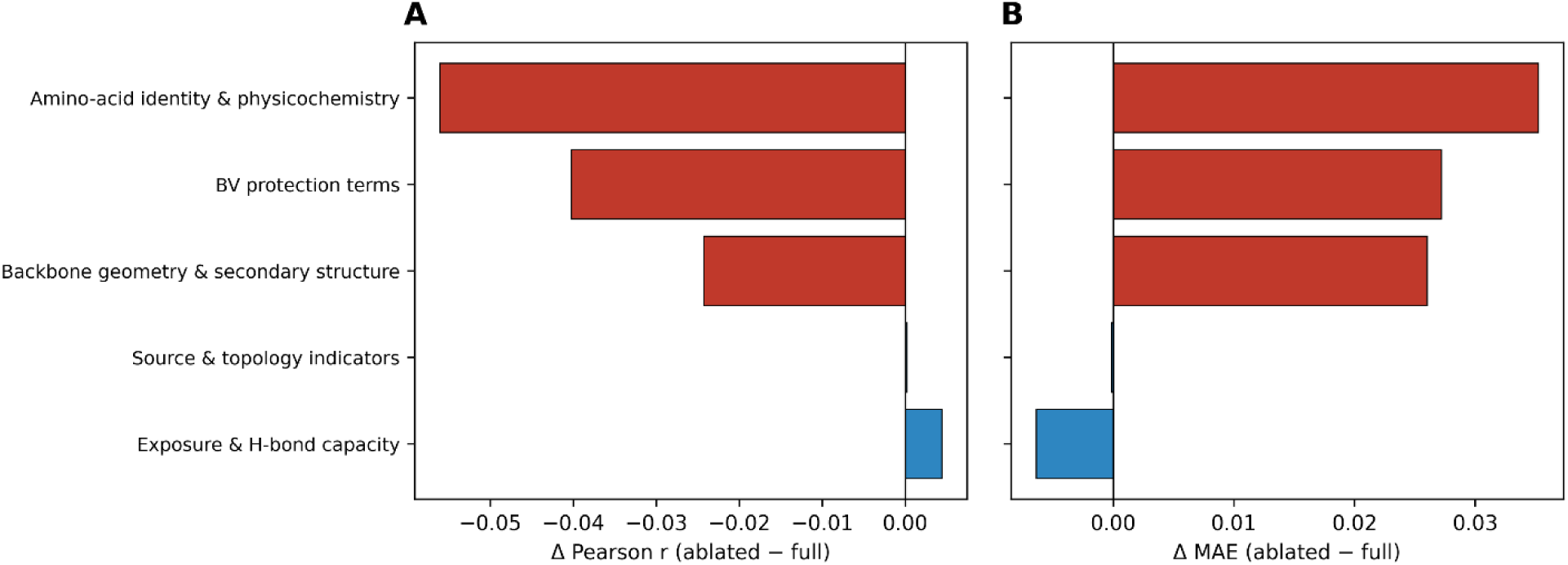
Feature-group ablation of the joint model. Test-time ablation was performed by zeroing each feature group in the trained joint model and re-evaluating across the 16 leave-one-protein-out folds. (A) Change in mean Pearson correlation relative to the full model (ablated − full); more negative values indicate greater performance loss upon removal. (B) Corresponding change in mean absolute error (MAE); positive values indicate worse performance. Amino-acid identity and physicochemistry and BV protection terms contributed most, whereas source and topology indicators had negligible effect and exposure and H-bond capacity features were redundant.

These results indicate that residue-level HDX prediction in the present framework depends most strongly on two complementary sources of information: local amino-acid physicochemistry and explicit physically motivated protection descriptors related to hydrogen bonding and burial. This interpretation is consistent with the mechanistic basis of HDX protection, in which intrinsic exchange propensity, local environment, and cooperative structural stabilization all contribute. The minimal effect of the source and topology indicators is expected, since these features are constant within each protein and therefore cannot influence the within-protein relative ranking that our evaluation and loss functions target; their inclusion thus serves as a conservative control confirming that the model’s predictions do not depend on dataset-of-origin or fold-label artifacts, and instead depend primarily on the transferable structural and physicochemical features in the representation.

Interestingly, ablating the exposure and H-bond capacity group did not reduce performance and produced a very small apparent increase in mean Pearson correlation. Given the modest magnitude of this effect and the limited number of held-out proteins, we interpret it as evidence of redundancy rather than benefit: these solvent-exposure and hydrogen-bond-capacity features are likely already captured, at least in part, by backbone geometry, secondary structure, and BV-derived protection descriptors. Overall, the ablation analysis supports a physically coherent picture in which residue chemistry, local structure, and BV-like protection heuristics jointly drive prediction accuracy.

## Discussion

Predicting residue-level hydrogen-exchange protection from protein structure remains difficult because exchange reflects not only the static local environment of each amide, but also the equilibrium accessibility of transient, exchange-competent conformations. No single static determinant, and no model based only on local interactions or only on cooperative unfolding, has been sufficient to explain observed residue-level exchange behavior. Classical phenomenological models such as Best–Vendruscolo (BV) therefore remain valuable because they are simple, physically interpretable, and often surprisingly effective. At the same time, machine-learning approaches are increasingly being applied to HDX data, including graph-neural-network scoring of candidate complex structures against HDX profiles [36] and hybrid physics/ML methods that use differential HDX-MS signatures to guide protein-ligand docking [37]. High-throughput intact-protein mHDX-MS now extends HDX measurements to a scale far beyond residue-resolved datasets, raising the practical question of whether abundant low-resolution exchange data can support residue-level learning.

Our main quantitative result is that a physics-informed graph neural network trained with residue-resolved supervision predicts residue-level protection substantially and significantly better than the classical BV and SASA baselines. Relative to BV, both the joint model and the strong-only model showed significant gains in mean Pearson correlation (joint, Δr = +0.117; strong-only, Δr = +0.107), with confidence intervals excluding zero. This indicates that the representation we designed, combining residue chemistry, structural context, and explicit physics-inspired descriptors, enables predictions that improve on classical protection heuristics rather than merely reproducing them. At the same time, the joint model did not significantly outperform the strong-only model (joint vs. strong-only Δr = +0.010; 95% CI [−0.012, +0.033]). Weak supervision was therefore compatible with residue-level learning, but it did not add measurable residue-level accuracy beyond what residue-resolved anchors already provided.

We interpret this pattern as a consequence of label resolvability (Fig. 2). Training from intact-protein mHDX-MS labels alone performed near chance at the residue level because an intact-protein measurement constrains only the distribution of opening energies across exchangeable sites, without specifying which value belongs to which residue. The signal is therefore permutation-degenerate with respect to residue identity: many residue-level assignments are equally consistent with the same whole-protein observable. Critically, the permutation invariance of the weak objective is not an arbitrary modeling choice but a faithful reflection of the measurement itself: because intact-protein mHDX-MS does not assign opening energies to specific residues, any residue-identity-preserving loss would impose assignments the data do not support. In this view, the limiting factor is not whether weak HDX data contain useful information at all, but whether that information is residue-resolvable in a way that can uniquely support residue-level supervision. The near-chance weak-only result, and the lack of a statistically significant additive benefit from joint training in the present benchmark, are therefore expected properties of the supervision signal rather than shortcomings of the model or the amount of training data. This distinction is important because failure of weak-only training does not imply absence of useful signal; rather, it indicates that the signal is not sufficiently identifiable at residue resolution.

This interpretation also points to the most promising path forward. Overlapping peptide-level HDX-MS occupies an intermediate regime: although individual peptide measurements are low-resolution, their overlap can encode partial residue-level information. Dedicated analysis methods already exploit this structure. HDsite deconvolves overlapping proteolytic fragments to approach single-residue resolution through isotopic-envelope fitting and site-resolved back-exchange correction [38], and PFNet infers residue-level localized stabilities (ΔG**_op_**) directly from standard peptide-level HDX-MS datasets [39]. These studies suggest that peptide-level HDX-MS, when appropriately deconvolved, may provide supervision approaching residue resolution at substantially higher throughput than HDX-NMR. Experimentally, electron-transfer or electron-capture dissociation (ETD/ECD)-based (or related radical-driven fragmentation) HDX-MS workflows can also localize deuterium uptake toward single-residue resolution, provided hydrogen scrambling is adequately controlled. A promising next step is therefore to test whether peptide-level HDX-MS, combined with computational deconvolution or ETD-based fragmentation, can be integrated with structure-based learning to provide scalable, higher-resolvability supervision.

The feature-group ablation supports a mechanistically coherent and structurally interpretable picture. Removing amino-acid identity and physicochemistry caused the largest performance drop (Δr = −0.056), and removing the BV protection terms caused the second largest (Δr = −0.040), identifying intrinsic chemical context and explicit hydrogen-bonding and burial descriptors as the dominant contributors. Backbone geometry and secondary structure contributed more modestly, whereas source and topology indicators had essentially no effect, indicating that the predictions do not depend heavily on dataset-of-origin or fold-label shortcuts. The negligible effect of removing the exposure and H-bond-capacity group is most naturally explained by redundancy with geometry, secondary-structure, and BV-derived descriptors, which already encode related accessibility and hydrogen-bonding information. More broadly, by design, the model integrates explicit physically motivated descriptors with learned graph features rather than replacing physical intuition with a purely black-box representation, functioning as a data-driven extension of classical protection descriptors in which residue chemistry and BV-like contact and hydrogen-bond terms remain central.

Several limitations temper these conclusions. The evaluation set, although to our knowledge among the largest standardized residue-resolved protection-factor benchmarks available, remains modest in absolute terms (16 proteins under leave-one-protein-out cross-validation), so per-fold variability is appreciable and the paired-bootstrap confidence intervals are correspondingly wide; absolute correlations, while clearly above baseline, remain moderate (mean joint Pearson r ≈ 0.44), underscoring how difficult residue-level protection prediction remains from static structure alone. The structural representation was intentionally simplified, using coarse secondary-structure indicators rather than full DSSP assignment, a centroid-based Cα burial proxy, and distance-heuristic hydrogen-bond counts; richer representations that better capture conformational flexibility or ensemble behavior may improve prediction. The ablation analysis was performed at test time and therefore measures feature reliance rather than strict training necessity. Finally, the weak-supervision conclusion is specific to intact-protein mHDX-MS; other weak modalities, particularly deconvolved peptide-level HDX-MS, may carry substantially more residue-resolvable information.

Looking ahead, the usefulness of HDX data for modeling or validating dynamic structural ensembles depends directly on the accuracy of the forward model linking a structural state to experimental protection. Even at a moderate correlation achieved here (r ≈ 0.44 versus 0.32 for BV), our static structure-only predictor is already practical as a physics-informed scoring or constraint term to identify regions departing from classical heuristics or to assess local fold stability in protein design. Furthermore, it represents a stepping stone toward deploying future absolute-value variants of our model to replace or augment fixed BV heuristics in ensemble-reweighting pipelines such as HDXer [26]. Reaching the higher quantitative accuracy needed to resolve subtle conformational states or absolute opening free energies will likely require combining dynamic ensemble descriptors with expanded, residue-informative HDX training sets.

In summary, we show that structure-aware graph learning can meaningfully surpass classical HDX protection models at residue resolution, and that framing weak HDX data in terms of label resolvability clarifies both why intact-protein supervision alone is insufficient and why peptide-level HDX-MS is a promising direction for scalable, residue-informative training.

## Methods

### Datasets

#### Large-scale weak supervision from intact-protein mHDX-MS

Weak supervision was derived from the recent large-scale intact-protein multiplexed HDX-MS (mHDX-MS) dataset reported in the original mHDX-MS study [35]. We used the processed per-protein opening-energy annotations provided in that resource and retained proteins for which both a structural model and weak HDX-derived target values were available. After preprocessing and structural filtering, the weak dataset contained 3,590 proteins.

For each protein, the weak target was constructed from the reported HDX-derived opening-energy profile (free_energy, or the charge-corrected equivalent when appropriate), which represents a ranked set of opening energies across exchangeable amides. Following the assumptions of the source study, these values were treated as a sorted distribution rather than as residue-assigned labels. Only measurable backbone amides were retained in the weak target. In practice, this mask excluded proline residues and the N-terminal amides not considered measurable in the mHDX-MS analysis. When configured to preserve the zero floor in the processed target, the resulting weak target length matched the number of measurable amides.

#### Residue-resolved strong supervision from HDX-NMR

Strong supervision was provided by residue-resolved HDX-NMR anchor proteins from two sources:

1. **Dataset 4** from the original mHDX-MS study [35], filtered to match the published experimental conditions as closely as possible (pH 6.0–6.5, temperature 292.5– 293.5 K, construct = “No-His”, and availability of observed rates / processed free-energy annotations).
2. **Literature HDX-NMR anchor proteins** were drawn primarily from the residue-resolved protection-factor benchmark compiled by Nguyen et al. [42], which assembled 10 proteins with matched HDX-NMR measurements and PDB structures from the prior literature, together with one additional protein collected from a separate published source [43]. The complete list of anchor proteins, associated structures, and original source references is provided in Table S4.

After filtering, deduplication, structure matching, and quality control, the final strong-supervision set comprised 16 anchor proteins: 6 from the original mHDX-MS study’s Dataset 4 and 10 from literature. These anchors spanned both designed mini-proteins and natural proteins.

#### Alignment and quality control of residue-resolved anchors

For literature anchors, residue-resolved values were mapped to structures using the reported PDB residue number and residue identity, with explicit checking of residue name consistency. For Dataset 4 anchors, values were aligned by sequence offset between the experimental sequence and the structural model, followed by residue-identity verification at each mapped position. Proteins with insufficient aligned residue-resolved labels were excluded.

These checks ensured that residue-resolved HDX-NMR values were assigned to the correct graph nodes. In the final benchmark set, all retained Dataset 4 anchors showed zero residue-identity mismatches after alignment verification.

Assembling continuous residue-resolved data is highly constrained: standardized numerical protection factors are not systematically deposited in structural or NMR repositories, and databases such as Start2Fold [32] curate exchange behavior primarily as ordinal folding categories rather than as continuous thermodynamic quantities. As a result, prior computational benchmarks of residue-level protection have been limited to on the order of ten proteins [42]. To our knowledge, the present 16-protein anchor set is therefore among the most comprehensive curated collections of continuous residue-resolved protection factors used for machine learning to date.

#### Protein graph representation

Each protein was represented as a multi-relational residue graph. Nodes corresponded to amino-acid residues in the structural model, and three edge types were included:

1. **Backbone edges** connecting sequential residues
2. **Hydrogen-bond-like edges** derived from backbone hydrogen-bond extraction
3. **Spatial proximity edges** connecting residues that were close in 3D space

This graph formulation allowed the model to jointly encode sequence-local, hydrogen-bonding, and tertiary packing information relevant to HDX protection.

#### Node features

Each residue was represented by a 50-dimensional feature vector organized into five groups. The amino-acid identity and physicochemistry group (features 0–26) comprised a 20-dimensional amino-acid one-hot encoding together with per-residue physicochemical descriptors (hydrophobicity, mass, side-chain ionization property, nominal charge, hydrogen-bonding tendency, aromaticity, and branched-side-chain indicator). The exposure and H-bond capacity group (features 27–31) comprised normalized solvent-accessible surface area, Cα half-sphere exposure (upper and lower), and backbone hydrogen-bond donor- and acceptor-like counts. The backbone geometry and secondary structure group (features 32–41) comprised sine and cosine encodings of the backbone φ and ψ angles, coarse secondary-structure indicators (helix, sheet, coil), a centroid-based Cα burial proxy, and Cβ half-sphere exposure (upper and lower). The source and topology indicators group (features 42–46) comprised binary indicators of data source (Nature anchor set, previous literature) and designed-fold topology (EEHEE, HHH, LysM). The BV protection terms group (features 47–49) comprised the within-protein normalized nonlocal contact count, normalized hydrogen-bond-like count, and normalized Best–Vendruscolo (BV) protection score. A complete feature dictionary is provided in Table S3. These five groups define the units used in the test-time feature-group ablation analysis (Fig. 4, Table S2).

### Weak and strong supervision targets

#### Weak target: distribution-level opening energies from intact-protein mHDX-MS

The weak supervision target for each protein was the sorted opening-energy profile derived from intact-protein mHDX-MS. Because the source experiment does not resolve which inferred opening energy corresponds to which residue, these values were not treated as residue-indexed labels. Instead, the model prediction over measurable amides was matched to the weak target as a distribution.

To make the weak target compatible across proteins, only residues in the measurable-amide mask were included. Weak targets and corresponding model outputs were standardized per protein before loss evaluation.

#### Strong target: residue-resolved HDX-NMR protection values

For strong supervision, residue-resolved HDX-NMR values were assigned directly to graph nodes. Only residues with valid mapped experimental values were included in the strong supervision mask. Prolines and residues lacking matched HDX-NMR measurements were excluded from the strong loss. The strong target was standardized per protein over the observed residues.

Because the evaluation dataset combined values reported in related but not always identical conventions (e.g., log protection factors or equivalent residue-resolved opening/free-energy quantities), all residue-level targets were normalized per protein before training and evaluation. This normalization restricted the training signal to residue-to-residue relative protection structure within each protein.

### Loss functions

#### Weak supervision loss

Weak supervision was implemented as a permutation-invariant distributional loss between the predicted residue-level outputs and the weak mHDX-MS target. For each protein, model predictions over measurable amides were extracted, standardized, sorted, and compared with the sorted weak target using a Wasserstein-style loss on the ordered vectors. This formulation enforces agreement with the distribution of predicted protections while remaining invariant to residue permutation.

This loss reflects the information content of intact-protein mHDX-MS: the ranked distribution of exchange-derived opening energies is supervised, but no residue identity is assumed.

#### Strong supervision loss

Strong supervision used a residue-masked robust regression loss between predicted residue-level outputs and the residue-resolved HDX-NMR target. Specifically, predictions at residues with valid strong labels were compared with the corresponding normalized experimental values using a Huber loss. This loss directly trains the model on residue identity.

#### Joint objective

For joint training, weak and strong losses were combined linearly:

L_joint = L_weak + lambda_NMR * L_strong with lambda_NMR = 10.0.

A single backward pass and optimizer step were performed per optimization cycle, ensuring that weak and strong gradients contributed simultaneously to the same parameter update within a single joint objective.

#### Model architecture

The predictive model was a physics-informed graph neural network operating on the multi-relational residue graph. Node features were first projected into a learned hidden representation, after which message passing was performed across the edge types to propagate sequential, hydrogen-bond-like, and tertiary structural information. The final node embeddings were mapped to a scalar residue-level output representing relative HDX protection.

The model was designed to integrate explicit physically motivated descriptors (including BV-like terms) with learned graph features rather than replacing physical intuition with a purely black-box representation.

#### Training regimes

Three training regimes were evaluated:

1. **Weak-only:** trained only on intact-protein mHDX-MS weak supervision
2. **Strong-only**: trained only on residue-resolved HDX-NMR anchors
3. **Joint**: trained simultaneously on weak and strong supervision

#### Training schedule

The weak-only model was trained for up to 60 epochs.

The strong-only and joint models were each trained for 40 epochs, using matched epoch budgets to enable a fair comparison between these supervision regimes.

For weak-only training, a validation split was drawn from eligible weak-supervision proteins. For strong-only and joint training, fixed training schedules were used because the strong anchor set was small and leave-one-protein-out evaluation was the primary target analysis.

#### Weak-train / test leakage control

For anchor proteins belonging to designed topological families (e.g., EEHEE, HHH, LysM), weak-supervision proteins with the same topology prefix as the held-out test anchor were excluded from the weak training pool. This reduced topology-level leakage from large design families into the corresponding held-out evaluation fold.

### Evaluation protocol

#### Leave-one-protein-out benchmarking

Performance was evaluated using leave-one-protein-out cross-validation over the 16 residue-resolved HDX-NMR anchor proteins. In each fold, one anchor protein was held out for testing, and the remaining anchors were used for strong supervision when applicable.

Weak supervision was provided by the intact-protein mHDX-MS dataset after any topology-aware exclusions.

#### Evaluation metrics

Performance was computed only on residues with valid residue-resolved HDX-NMR targets in the held-out protein. The primary metrics were:

- **Pearson correlation**
- **Spearman correlation**
- **Mean absolute error (MAE)**
- **Top-20 precision**, defined as the overlap between the experimentally most protected residues and the top-ranked predicted residues

All metrics were computed per held-out protein, and summary values are reported as the mean and standard deviation across the 16 evaluation folds.

#### Baselines

Two baseline predictors were evaluated on the same held-out proteins:

1. **SASA baseline**: A solvent-accessibility-based ranking baseline
2. **Best–Vendruscolo (BV) baseline**: A classical HDX protection predictor based on hydrogen bonding and contact density

These baselines provided interpretable structural references against which the learned model could be compared.

### Statistical analysis

To compare models fairly across the same set of held-out proteins, we used paired bootstrap resampling over the 16 evaluation folds. For each comparison, paired per-protein metric differences were resampled with replacement for 10,000 bootstrap replicates, and 95% confidence intervals were computed from the empirical percentile range. We additionally report P(favorable), defined as the fraction of bootstrap replicates in which the paired difference favored the model over the comparator, such that values near 1 indicate strong and consistent evidence of improvement. The primary paired-bootstrap comparisons reported in the manuscript are joint vs BV, joint vs SASA, strong-only vs BV, and joint vs strong-only. A result was considered meaningfully improved when the paired bootstrap confidence interval for the mean difference excluded zero.

### Feature-group ablation

To assess which input feature groups contributed most to prediction, we performed test-time feature-group ablation on the trained joint model. Each predefined feature group was zeroed while leaving all other inputs unchanged, and performance was re-evaluated across the 16 held-out proteins. The resulting change in Pearson correlation, Spearman correlation, MAE, and top-20 precision was averaged across folds.

The ablated feature groups were:

- amino-acid identity and physicochemistry
- exposure and H-bond capacity
- backbone geometry and secondary structure
- source and topology indicators
- BV protection terms

This analysis was used to interpret which classes of information most strongly supported residue-level HDX prediction.

## Data and Code Availability

All experimental HDX datasets and protein structures analyzed in this study are publicly available from their original published sources: the intact-protein mHDX-MS resource and HDX-NMR anchors [35] are available via Zenodo (https://doi.org/10.5281/zenodo.14983480), the literature HDX-NMR protection-factor benchmark was compiled by Nguyen et al. [42], and all protein structures are available from the Protein Data Bank (PDB accession codes listed in Table S4).

## Acknowledgments

We thank Markus Koglin, Viktor Hornak, Uwe Mueller, Mark McCoy, and Yue Fu at Merck & Co., Inc., Rahway, NJ, USA, for helpful discussions, guidance, and constructive feedback on the manuscript.

Z.K. gratefully acknowledges Prof. S. Walter Englander (University of Pennsylvania) for years of mentorship and many inspiring discussions on the structural and biophysical determinants of protein hydrogen exchange, which laid the intellectual foundation for this work. Z.K. and D.M. also dedicate this work to the memory of Nino Campobasso, a dear friend, colleague, and exceptional HDX scientist.

## Competing Interests

Z.K., H.Z., R.R., and M.G. are employees of Merck Sharp & Dohme LLC, a subsidiary of Merck & Co., Inc., Rahway, NJ, USA, and may hold stock or stock options in Merck & Co., Inc., Rahway, NJ, USA.

D.M. is an employee of WuXi AppTec, Natick, MA, USA. The authors declare no other competing interests.

## Supporting Information

**Table S1.** Overall benchmark summary. Mean performance of each model and baseline across the 16 leave-one-protein-out cross-validation folds. Pearson and Spearman correlations are reported as mean ± standard deviation across folds; MAE and top-20 precision are reported as fold means. SASA, solvent-accessible surface area baseline; BV, Best–Vendruscolo baseline. Weak-only, strong-only, and joint denote models trained with intact-protein mHDX-MS labels only, residue-resolved HDX-NMR anchors only, or both, respectively.

| Model | Mean Pearson r | Mean Spearman ρ | Mean MAE | Mean Top-20 | n folds |
|---|---|---|---|---|---|
| SASA baseline | 0.169 ± 0.253 | 0.152 ± 0.261 | 1.025 | 0.258 | 16 |
| BV baseline | 0.320 ± 0.296 | 0.319 ± 0.280 | 0.928 | 0.371 | 16 |
| Weak-only | 0.049 ± 0.214 | 0.014 ± 0.199 | 1.093 | 0.257 | 16 |
| Strong-only | 0.428 ± 0.242 | 0.381 ± 0.201 | 0.827 | 0.429 | 16 |
| Joint | 0.437 ± 0.250 | 0.407 ± 0.222 | 0.821 | 0.414 | 16 |

**Table S2.** Feature-group ablation summary. Change in each performance metric (ablated – full joint model) upon zeroing each feature group, averaged across the 16 leave-one-protein-out folds. Negative ΔPearson/ΔSpearman and positive ΔMAE indicate performance loss upon removal of a feature group. The amino-acid identity and physicochemistry group and the BV protection terms are the most informative; backbone geometry and secondary structure contribute modestly; source and topology indicators have negligible effect; and exposure and H-bond capacity features are redundant. ΔTop-20 is reported for completeness but behaved less consistently across groups given the small fold count.

| Feature group | ΔPearson | ΔSpearman | ΔMAE | ΔTop-20 |
|---|---|---|---|---|
| Amino-acid identity & physicochemistry | −0.056 | −0.076 | 0.035 | −0.009 |
| BV protection terms | −0.040 | −0.054 | 0.027 | 0.055 |
| Backbone geometry & secondary structure | −0.024 | −0.002 | 0.026 | −0.046 |
| Source & topology indicators | 0 | −0.000 | −0.000 | 0 |
| Exposure & H-bond capacity | 0.004 | −0.000 | −0.006 | −0.003 |

**Table S3.**
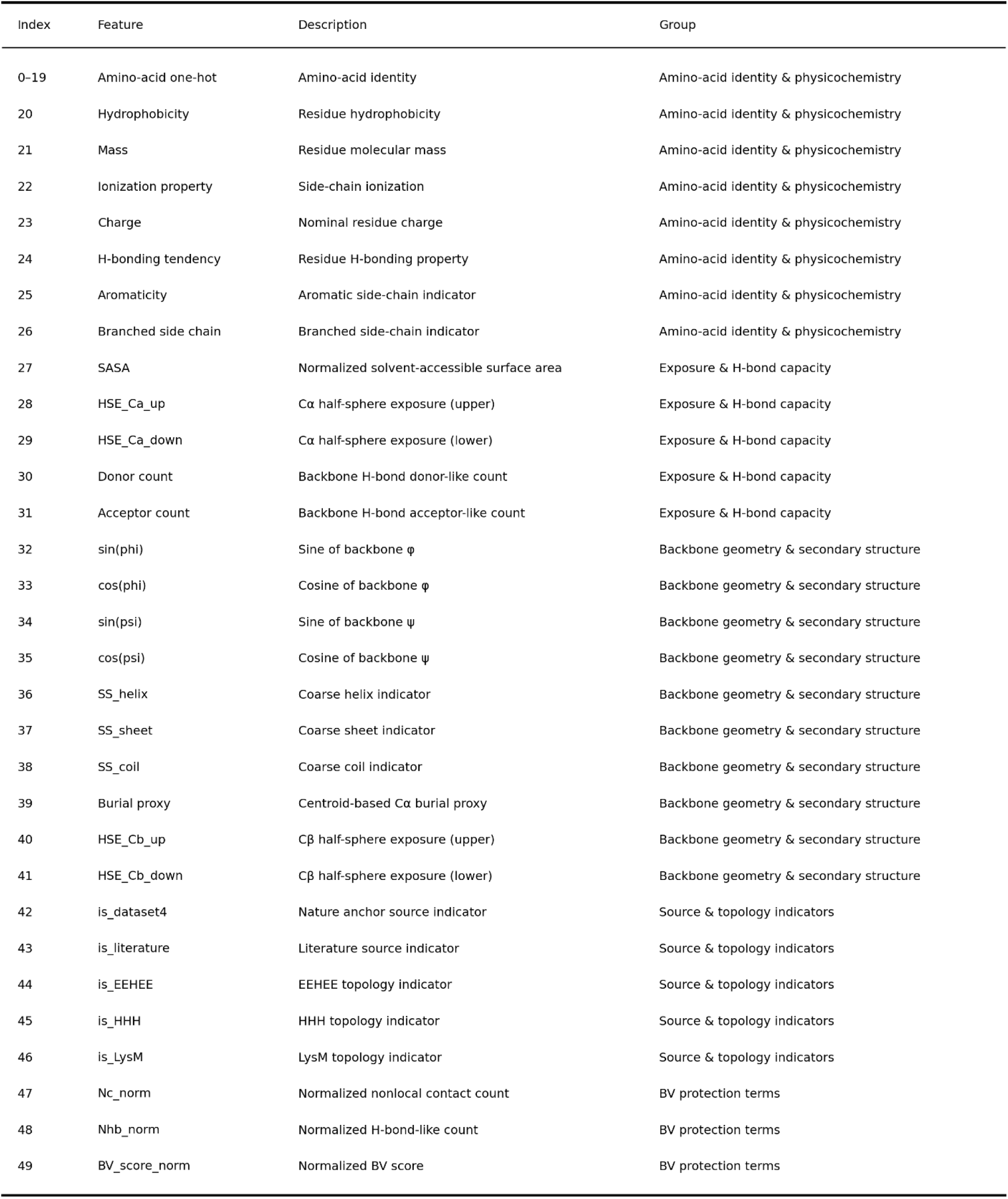
Node feature dictionary. Complete list of the 50 per-residue node features used in the graph representation, with descriptions and feature-group assignments. Feature groups correspond to those used in the ablation analysis (Fig. 4, Table S2).

| Index | Feature | Description | Group |
|---|---|---|---|
| 0–19 | Amino-acid one-hot | Amino-acid identity | Amino-acid identity & physicochemistry |
| 20 | Hydrophobicity | Residue hydrophobicity | Amino-acid identity & physicochemistry |
| 21 | Mass | Residue molecular mass | Amino-acid identity & physicochemistry |
| 22 | Ionization property | Side-chain ionization | Amino-acid identity & physicochemistry |
| 23 | Charge | Nominal residue charge | Amino-acid identity & physicochemistry |
| 24 | H-bonding tendency | Residue H-bonding property | Amino-acid identity & physicochemistry |
| 25 | Aromaticity | Aromatic side-chain indicator | Amino-acid identity & physicochemistry |
| 26 | Branched side chain | Branched side-chain indicator | Amino-acid identity & physicochemistry |
| 27 | SASA | Normalized solvent-accessible surface area | Exposure & H-bond capacity |
| 28 | HSE_Ca_up | Cα half-sphere exposure (upper) | Exposure & H-bond capacity |
| 29 | HSE_Ca_down | Cα half-sphere exposure (lower) | Exposure & H-bond capacity |
| 30 | Donor count | Backbone H-bond donor-like count | Exposure & H-bond capacity |
| 31 | Acceptor count | Backbone H-bond acceptor-like count | Exposure & H-bond capacity |
| 32 | sin(phi) | Sine of backbone φ | Backbone geometry & secondary structure |
| 33 | cos(phi) | Cosine of backbone φ | Backbone geometry & secondary structure |
| 34 | sin(psi) | Sine of backbone ψ | Backbone geometry & secondary structure |
| 35 | cos(psi) | Cosine of backbone ψ | Backbone geometry & secondary structure |
| 36 | SS_helix | Coarse helix indicator | Backbone geometry & secondary structure |
| 37 | SS_sheet | Coarse sheet indicator | Backbone geometry & secondary structure |
| 38 | SS_coil | Coarse coil indicator | Backbone geometry & secondary structure |
| 39 | Burial proxy | Centroid-based Cα burial proxy | Backbone geometry & secondary structure |
| 40 | HSE_Cb_up | Cβ half-sphere exposure (upper) | Backbone geometry & secondary structure |
| 41 | HSE_Cb_down | Cβ half-sphere exposure (lower) | Backbone geometry & secondary structure |
| 42 | is_dataset4 | Nature anchor source indicator | Source & topology indicators |
| 43 | is_literature | Literature source indicator | Source & topology indicators |
| 44 | is_EEHEE | EEHEE topology indicator | Source & topology indicators |
| 45 | is_HHH | HHH topology indicator | Source & topology indicators |
| 46 | is_LysM | LysM topology indicator | Source & topology indicators |
| 47 | Nc_norm | Normalized nonlocal contact count | BV protection terms |
| 48 | Nhb_norm | Normalized H-bond-like count | BV protection terms |
| 49 | BV_score_norm | Normalized BV score | BV protection terms |

**Table S4.** Residue-resolved anchor proteins used in the final benchmark set and their source references. The final anchor set comprised 16 proteins: 6 drawn from the mHDX-MS study [35] and 10 from literature sources, primarily from the benchmark compiled by Nguyen et al. [42], together with one additional literature source [43]. “No. of residues with matched experimental values” denotes the number of residues retained after mapping residue-resolved target values to the corresponding structure in the final benchmark set. For literature proteins these values were protection-factor measurements; for anchors drawn from the mHDX-MS study they were residue-resolved opening-energy-derived targets from the source dataset. Value ranges are reported on the same transformed scale used in model training and evaluation. One literature protein initially considered (1TM1) was excluded after filtering because of insufficient mapped anchor coverage.

| **Protein** | **Structure ID / PDB ID** | **Seq. len.** | **Matched exp. res.** | **Value range (min–max)** | **Anchor source** | **Structure reference** | **HDX-NMR / exp. reference** |
|---|---|---|---|---|---|---|---|
| LysM_3314 | A0A1M4TPA0.1_619-660 | 45 | 26 | 2.6–6.1 | mHDX-MS study [35] | [35] | [35] |
| EEHEE_rd4_0642 | EEHEE_rd4_0642 | 47 | 30 | 2.1–5.7 | mHDX-MS study [35] | [35] | [35] |
| EEHEE_rd4_0871_K31L_E36V | EEHEE_rd4_0871_K31L_E36V | 46 | 22 | 1.7–5.9 | mHDX-MS study [35] | [35] | [35] |
| EEHEE_rd4_0871 | EEHEE_rd4_0871 | 47 | 18 | 1.3–5.6 | mHDX-MS study [35] | [35] | [35] |
| HHH_rd4_0518_R35D_G45L | HHH_rd4_0518_R35D_G45L | 46 | 30 | 1.2–7.3 | mHDX-MS study [35] | [35] | [35] |
| HHH_rd4_0518 | HHH_rd4_0518 | 47 | 21 | 2.6–6.2 | mHDX-MS study [35] | [35] | [35] |
| Barnase | 1A2P | 108 | 41 | 3.8–6.1 | Nguyen et al. benchmark [42] | Martin et al. (1999) | Clarke and Fersht (1996) |
| Colicin E7 / Im7 | 1AYI | 86 | 25 | 1.5–5.0 | Nguyen et al. benchmark [42] | Dennis et al. (1998) | Gorski et al. (2004) |
| Barstar | 1BTA | 89 | 15 | 3.4–4.8 | Nguyen et al. benchmark [42] | Lubienski et al. (1994) | Bhuyan and Udgaonkar (1998) |
| CheY | 1CYE | 129 | 38 | 3.3–4.8 | Nguyen et al. benchmark [42] | Santoro et al. (1995) | Lacroix et al. (1997) |
| Ribonuclease A | 1FS3 | 124 | 25 | 3.7–7.5 | Nguyen et al. benchmark [42] | Chatani et al. (2002) | Neira et al. (1999) |
| Horse heart cyt c | 1HRC | 125 | 54 | 2.7–10.1 | Additional literature [43] | Bushnell et al. (1990) | Milne et al. (1998) |
| Staph. nuclease | 1SNO | 136 | 101 | 0.1–7.7 | Nguyen et al. benchmark [42] | Truckses et al. (1996) | Skinner et al. (2012) |
| Ubiquitin | 1UBQ | 76 | 41 | 1.3–5.6 | Nguyen et al. benchmark [42] | Vijay-Kumar et al. (1987) | Pan and Briggs (1992) |
| UCH-L1 | 2ETL | 223 | 51 | 4.4–7.3 | Nguyen et al. benchmark [42] | Das et al. (2006) | Lou et al. (2016) |
| β-lactoglobulin | 3BLG | 162 | 80 | 1.7–4.7 | Nguyen et al. benchmark [42] | Qin et al. (1998) | Forge et al. (2000) |

**References for Table S4 literature entries**
**Structure references**
• Martin C, Richard V, Salem M, Hartley R, Mauguen Y. (1999). Refinement and structural analysis of barnase at 1.5 Å resolution. *Acta Crystallographica Section D: Biological Crystallography* 55:386–398.
• Dennis CA, Videler H, Pauptit RA, Wallis R, James R, Moore GR, Kleanthous C. (1998). A structural comparison of the colicin immunity proteins Im7 and Im9 gives new insights into the molecular determinants of immunity protein specificity. *Biochemical Journal* 333:183–191.
• Lubienski MJ, Bycroft M, Freund SMV, Fersht AR. (1994). Three-dimensional solution structure and 13C assignments of barstar using nuclear magnetic resonance spectroscopy. *Biochemistry* 33:8866–8877.
• Santoro J, Bruix M, Pascual J, López E, Serrano L, Rico M. (1995). Three-dimensional structure of chemotactic CheY protein in aqueous solution by nuclear magnetic resonance methods. *Journal of Molecular Biology* 247:717–725.
• Chatani E, Hayashi R, Moriyama H, Ueki T. (2002). Conformational strictness required for maximum activity and stability of bovine pancreatic ribonuclease A as revealed by crystallographic study of three Phe120 mutants at 1.4 Å resolution. *Protein Science* 11:72–81.
• Bushnell GW, Louie GV, Brayer GD. (1990). High-resolution three-dimensional structure of horse heart cytochrome c. *Journal of Molecular Biology* 214:585–595.
• Truckses DM, Somoza JR, Prehoda KE, Miller SC, Markley JL. (1996). Coupling between trans/cis proline isomerization and protein stability in staphylococcal nuclease. *Protein Science* 5:1907–1916.
• Vijay-Kumar S, Bugg CE, Cook WJ. (1987). Structure of ubiquitin refined at 1.8 Å resolution. *Journal of Molecular Biology* 194:531–544.
• Das C, Hoang QQ, Kreinbring CA, Luchansky SJ, Meray RK, Ray SS, Lansbury PT, Ringe D, Petsko GA. (2006). Structural basis for conformational plasticity of the Parkinson’s disease-associated ubiquitin hydrolase UCH-L1. *Proceedings of the National Academy of Sciences of the United States of America* 103:4675–4680.
• Qin BY, Bewley MC, Creamer LK, Baker HM, Baker EN, Jameson GB. (1998). Structural basis of the Tanford transition of bovine β-lactoglobulin. *Biochemistry* 37:14014–14023.
**HDX-NMR / experimental references**
• Clarke J, Fersht AR. (1996). An evaluation of the use of hydrogen exchange at equilibrium to probe intermediates on the protein folding pathway. *Folding and Design* 1:243–254.
• Gorski SA, Le Duff CS, Capaldi AP, Kalverda AP, Beddard GS, Moore GR, Radford SE. (2004). Equilibrium hydrogen exchange reveals extensive hydrogen-bonded secondary structure in the on-pathway intermediate of Im7. *Journal of Molecular Biology* 337:183–193.
• Bhuyan AK, Udgaonkar JB. (1998). Two structural subdomains of barstar detected by rapid-mixing NMR measurement of amide hydrogen exchange. *Proteins* 30:295–308.
• Lacroix E, Bruix M, López-Hernández E, Serrano L, Rico M. (1997). Amide hydrogen exchange and internal dynamics in the chemotactic protein CheY from *Escherichia coli*. *Journal of Molecular Biology* 271:472–487.
• Neira JL, Sevilla P, Menéndez M, Bruix M, Rico M. (1999). Hydrogen exchange in ribonuclease A and ribonuclease S: Evidence for residual structure in the unfolded state under native conditions. *Journal of Molecular Biology* 285:627–643.
• Milne JS, Mayne L, Roder H, Wand AJ, Englander SW. (1998). Determinants of protein hydrogen exchange studied in equine cytochrome c. *Protein Science* 7:739–745.
• Skinner JJ, Lim WK, Bédard S, Black BE, Englander SW. (2012). Protein dynamics viewed by hydrogen exchange. *Protein Science* 21:996–1005.
• Pan Y, Briggs MS. (1992). Hydrogen exchange in native and alcohol forms of ubiquitin. *Biochemistry* 31:11405–11412.
• Lou SC, Wetzel S, Zhang H, Crone EW, Lee YT, Jackson SE, Hsu SD. (2016). The knotted protein UCH-L1 exhibits partially unfolded forms under native conditions that share common structural features with its kinetic folding intermediates. *Journal of Molecular Biology* 428:2507–2520.
• Forge V, Hoshino M, Kuwata K, Arai M, Kuwajima K, Batt CA, Goto Y. (2000). Is folding of β-lactoglobulin non-hierarchic? Intermediate with native-like β-sheet and non-native α-helix. *Journal of Molecular Biology* 296:1039–1051.

## Notes

https://zenodo.org/records/14983481

### Competing Interest Statement

Z.K., H.Z., R.R., and M.G. are employees of Merck Sharp & Dohme LLC, a subsidiary of Merck & Co., Inc., Rahway, NJ, USA, and may hold stock or stock options in Merck & Co., Inc., Rahway, NJ, USA. D.M. is an employee of WuXi AppTec, Natick, MA, USA. The authors declare no other competing interests.

## References

1. Englander SW, Mayne L, Bai Y, Sosnick TR. (1997). Hydrogen exchange: The modern legacy of Linderstrøm-Lang. Protein Sci, 6(6): 1101–1109.

2. Engen JR. (2009). Analysis of protein conformation and dynamics by hydrogen/deuterium exchange MS. Anal Chem, 81(19): 7870–7875.

3. Englander SW. (2000). Protein folding intermediates and pathways studied by hydrogen exchange. Annu Rev Biophys Biomol Struct, 29: 213–238.

4. James EI, Murphree TA, Vorauer C, Engen JR, Guttman M. (2022). Advances in hydrogen/deuterium exchange mass spectrometry and the pursuit of challenging biological systems. Chem Rev, 122(8): 7562–7623.

5. Hvidt A, Nielsen SO. (1966). Hydrogen exchange in proteins. Adv Protein Chem, 21: 287–386.

6. Bai Y, Milne JS, Mayne L, Englander SW. (1993). Primary structure effects on peptide group hydrogen exchange. Proteins, 17(1): 75–86.

7. Englander SW, Mayne L, Kan ZY, Hu W. (2016). Protein folding—how and why: By hydrogen exchange, fragment separation, and mass spectrometry. Annu Rev Biophys, 45: 135–152.

8. Wei H, Mo J, Tao L, Russell RJ, Tymiak AA, Chen G, Iacob RE, Engen JR. (2014). Hydrogen/deuterium exchange mass spectrometry for probing higher order structure of protein therapeutics: Methodology and applications. Drug Discov Today, 19(1): 95–102.

9. Devaurs D, Antunes DA, Borysik AJ. (2022). Computational modeling of molecular structures guided by hydrogen-exchange data. J Am Soc Mass Spectrom, 33(2): 215–237.

10. Skinner JJ, Lim WK, Bédard S, Black BE, Englander SW. (2012). Protein hydrogen exchange: Testing current models. Protein Sci, 21(7): 987–995.

11. Woodward CK, Hilton BD. (1980). Hydrogen isotope exchange kinetics of single protons in bovine pancreatic trypsin inhibitor. Biophys J, 32(1): 561–575.

12. Truhlar SM, Croy CH, Torpey JW, Koeppe JR, Komives EA. (2006). Solvent accessibility of protein surfaces by amide H/2H exchange MALDI-TOF mass spectrometry. J Am Soc Mass Spectrom, 17(11): 1490–1497.

13. Anderson JS, Hernández G, LeMaster DM. (2008). A billion-fold range in acidity for the solvent-exposed amides of *Pyrococcus furiosus* rubredoxin. Biochemistry, 47(23): 6178–6188.

14. McAllister RG, Konermann L. (2015). Challenges in the interpretation of protein H/D exchange data: A molecular dynamics simulation perspective. Biochemistry, 54(16): 2683–2692.

15. Skinner JJ, Lim WK, Bédard S, Black BE, Englander SW. (2012). Protein dynamics viewed by hydrogen exchange. Protein Sci, 21(7): 996–1005.

16. Persson F, Halle B. (2015). How amide hydrogens exchange in native proteins. Proc Natl Acad Sci USA, 112(33): 10383–10388.

17. Park IH, Venable JD, Steckler C, Cellitti SE, Lesley SA, Spraggon G, Brock A. (2015). Estimation of hydrogen-exchange protection factors from MD simulation based on amide hydrogen bonding analysis. J Chem Inf Model, 55(9): 1914–1925.

18. LeMaster DM, Anderson JS, Hernández G. (2009). Peptide conformer acidity analysis of protein flexibility monitored by hydrogen exchange. Biochemistry, 48(39): 9256–9265.

19. Mohammadiarani H, Shaw VS, Neubig RR, Vashisth H. (2018). Interpreting hydrogen– deuterium exchange events in proteins using atomistic simulations: Case studies on regulators of G-protein signaling proteins. J Phys Chem B, 122(40): 9314–9323.

20. Vendruscolo M, Paci E, Dobson CM, Karplus M. (2003). Rare fluctuations of native proteins sampled by equilibrium hydrogen exchange. J Am Chem Soc, 125(51): 15686–15687.

21. Best RB, Vendruscolo M. (2006). Structural interpretation of hydrogen exchange protection factors in proteins: Characterization of the native state fluctuations of CI2. Structure, 14(1): 97–106.

22. Kieseritzky G, Morra G, Knapp EW. (2006). Stability and fluctuations of amide hydrogen bonds in a bacterial cytochrome c: A molecular dynamics study. J Biol Inorg Chem, 11(1): 26–40.

23. Devaurs D, Antunes DA, Papanastasiou M, Moll M, Ricklin D, Lambris JD, Kavraki LE. (2017). Coarse-grained conformational sampling of protein structure improves the fit to experimental hydrogen-exchange data. Front Mol Biosci, 4: 13.

24. Hilser VJ, Freire E. (1996). Structure-based calculation of the equilibrium folding pathway of proteins: Correlation with hydrogen exchange protection factors. J Mol Biol, 262(5): 756–772.

25. Liu T, Pantazatos D, Li S, Hamuro Y, Hilser VJ, Woods VL. (2012). Quantitative assessment of protein structural models by comparison of H/D exchange MS data with exchange behavior accurately predicted by DXCOREX. J Am Soc Mass Spectrom, 23(1): 43–56.

26. Bradshaw RT, Marinelli F, Faraldo-Gómez JD, Forrest LR. (2020). Interpretation of HDX data by maximum-entropy reweighting of simulated structural ensembles. Biophys J, 118(7): 1649–1664.

27. Wan H, Ge Y, Razavi A, Voelz VA. (2020). Reconciling simulated ensembles of apomyoglobin with experimental hydrogen/deuterium exchange data using Bayesian inference and multiensemble Markov state models. J Chem Theory Comput, 16(2): 1333–1348.

28. Kihn KC, Wilson T, Smith AK, Bradshaw RT, Wintrode PL, Forrest LR, Wilks A, Deredge DJ. (2021). Modeling the native ensemble of PhuS using enhanced sampling MD and HDX-ensemble reweighting. Biophys J, 120(23): 5141–5157.

29. Tartaglia GG, Cavalli A, Vendruscolo M. (2007). Prediction of local structural stabilities of proteins from their amino acid sequences. Structure, 15(2): 139–143.

30. Lobanov MY, Suvorina MY, Dovidchenko NV, Sokolovskiy IV, Surin AK, Galzitskaya OV. (2013). A novel web server predicts amino acid residue protection against hydrogen-deuterium exchange. Bioinformatics, 29(11): 1375–1381.

31. Claesen J, Politis A. (2019). POPPeT: A new method to predict the protection factor of backbone amide hydrogens. J Am Soc Mass Spectrom, 30(1): 67–76.

32. Pancsa R, Varadi M, Tompa P, Vranken WF. (2016). Start2Fold: A database of hydrogen/deuterium exchange data on protein folding and stability. Nucleic Acids Res, 44(D1): D429–D434.

33. Raimondi D, Orlando G, Pancsa R, Khan T, Vranken WF. (2017). Exploring the sequence-based prediction of folding initiation sites in proteins. Sci Rep, 7(1): 8826.

34. Masson GR, Burke JE, Ahn NG, Anand GS, Borchers C, Brier S, et al. (2019). Recommendations for performing, interpreting and reporting hydrogen deuterium exchange mass spectrometry (HDX-MS) experiments. Nat Methods, 16(7): 595–602.

35. Ferrari, Á.J.R., Dixit, S.M., Thibeault, J. et al. (2026) Large-scale discovery, analysis and design of protein energy landscapes. Nature, 654:1108–1118.

36. Wang L, Tucs A, Ding S, Tsuda K, Sljoka A (2025) HDXRank: A Deep Learning Framework for Ranking Protein Complex Predictions with Hydrogen−Deuterium Exchange Data. J. Chem. Theory Comput. 21:7173−7187.

37. Vincent M. Lowe, Ally K. Smith, Rinky Parakra, Eucolona Toci, Caren Freel Meyers, Daniel Deredge (2026) MInt-HDX: Leveraging Hydrogen-Deuterium Exchange Mass Spectrometry and Machine-Learning to Improve Protein-Ligand Docking. bioRxiv 2026.07.14.738285;

38. Kan ZY, Walters BT, Mayne L, Englander SW. (2013) Protein hydrogen exchange at residue resolution by proteolytic fragmentation mass spectrometry analysis. Proc Natl Acad Sci U S A. 110(41):16438–43.

39. Lu, C., Weber, K.C., McBride, S.K. et al. (2026) A machine learning method for calculating highly localized protein stabilities. Nat Commun. doi.org/10.1038/s41467-026-75590-9.

40. Gilmer J, Schoenholz SS, Riley PF, Vinyals O, Dahl GE. (2017). Neural message passing for quantum chemistry. Proc Mach Learn Res, 70:1263–1272.

41. Battaglia PW, Hamrick JB, Bapst V, Sanchez-Gonzalez A, Zambaldi V, Malinowski M, et al. (2018). Relational inductive biases, deep learning, and graph networks. arXiv 1806.01261.

42. Nguyen TT, Marzolf DR, Seffernick JT, Heinze S, Lindert S. (2022) Protein structure prediction using residue-resolved protection factors from hydrogen-deuterium exchange NMR. Structure. 30:313–320.e3.

43. John S. Milne, Leland Mayne, H. Roder, A. Joshua Wand, and S. Walter Englander (1998). Determinants of protein hydrogen exchange studied in equine Cytochrome c. Protein Science 7:739–745.

